# Single-cell transcriptomic profiling reveals dysregulated CD8^+^ memory T cell states in Birdshot Chorioretinopathy

**DOI:** 10.64898/2026.12.04.771377

**Authors:** George Maiti, Chaitra Sreenivasaiah, Teesta Naskar, Madhuri Koduri, Alireza Khodadadi-Jamayran, Jonas J. W. Kuiper, Shukti Chakravarti, C. Michael Samson

**Affiliations:** Department of Ophthalmology, NYU Grossman School of Medicine, New York, USA; Applied Bioinformatics Laboratories, Office of Science and Research, NYU Grossman School of Medicine, New York, USA; Department of Neuroscience, Icahn School of Medicine at Mount Sinai, New York, USA; Department of Ophthalmology, University Medical Center Utrecht, University of Utrecht, Utrecht, Netherlands; Department of Pathology, NYU Grossman School of Medicine, New York, USA

**Keywords:** Memory T cell, Birdshot retinochoroidopathy, Autoimmunity, Cytotoxicity, Interferon, scRNA-seq, Uveitis

## Abstract

Birdshot chorioretinopathy (BSCR) is a rare, vision-threatening posterior uveitis strongly associated with the HLA-A29 allele and characterized by chronic, often indolent ocular inflammation and progressive retinal injury. Although CD8^+^ T cells are implicated in disease pathogenesis through MHC class I-restricted antigen presentation, the phenotypic composition and transcriptional states of circulating CD8^+^ T cell subsets remain poorly characterized. Here, we reanalyzed single-cell RNA sequencing (scRNA-seq) data from peripheral blood mononuclear cells (PBMCs) from 12 BSCR patients and 12 healthy controls (HCs), comprising 62,920 cells after quality control. Unsupervised clustering of the CD8^+^ T cell compartment resolved 9 transcriptionally distinct subsets, including naive, central memory, effector memory, and cytotoxic-like memory T cell populations. BSCR patients showed significantly higher proportions of cytotoxic-like central (T_CM-CTL_) and effector memory (T_EM-CTL_) CD8^+^ T cells, with transcriptional upregulation of cytolytic effectors, pro-inflammatory cytokines, and exhaustion-associated markers compared to HCs. The expanded memory subsets showed significantly increased type I and II interferon signaling, activation of the NF-κB and IL-2 pathways, and augmented cytolytic function. Ingenuity Pathway Analysis predicted several upstream regulators, including IRF1, STAT4, and DDX58, consistent with an interferon-driven immune program. Weighted gene co-expression network analysis identified a disease-associated cytotoxicity module with hub genes including *PRF1, NKG7* and *CX3CR1*. Collectively, these findings demonstrate that BSCR is characterized by coordinated transcriptional reprogramming of CD8^+^ T_EM-CTL_ and T_CM-CTL_ cells toward cytotoxic and inflammatory effector states, providing mechanistic insights into disease chronicity and identifying candidate immune biomarkers for disease monitoring and therapeutic targeting.

**Highlights:**

- Cytotoxic-like central and effector memory CD8⁺ T cells are selectively expanded in BSCR
- Expanded memory CD8⁺ T cells exhibit enhanced interferon, NF-κB and cytolytic programs
- WGCNA identifies a cytotoxicity co-expression module with hub genes PRF1, NKG7 and CX3CR1
- Memory CD8⁺ T cell reprogramming implicates MHC-I-restricted autoimmunity in BSCR pathogenesis

## 1. Introduction

Birdshot chorioretinopathy (BSCR) is a rare, chronic vision-threatening form of noninfectious posterior uveitis characterized by cream-colored, hypopigmented lesions radiating from the optic disc to the midperipheral fundus^1^. Remarkably, over 95% of patients carry HLA-A29, which encodes a major histocompatibility complex I (MHC I) antigen, making BSCR one of the strongest HLA-associated diseases and a powerful model for dissecting MHC I-driven, tissue-specific autoimmunity^2,3^. However, despite this genetic signature implicating antigen presentation and T cell recognition, the mechanisms sustaining chronic inflammation and progressive retinal damage remain poorly understood, underscoring an urgent need to unravel BSCR’s immunopathogenesis to inform targeted therapies and prevent irreversible vision loss^4–6^.

A defining clinical feature of BSCR is its chronic, indolent inflammatory course with intermittent episodes of ocular inflammation and the potential for progressive retinal dysfunction. Importantly, conventional clinical assessments may fail to detect ongoing inflammatory activity, such that apparent clinical quiescence does not necessarily indicate complete disease control^7^. This clinical pattern suggests long-lived immune populations that contribute to sustained or recurrent inflammatory activity, even when overt clinical signs are minimal. Memory T cell subsets are compelling candidates implicated in disease chronicity, relapse, and treatment resistance in multiple sclerosis, rheumatoid arthritis, Sjögren’s disease, and autoimmune dermatitis^8–11^. Distinct subsets, including central (T_CM_) and effector (T_EM_) memory T cells, and terminally differentiated effector memory T cells re-expressing CD45RA (T_TEMRA_), contribute nonredundant pathogenic functions^12–14^. T_CM_ cells provide long-term persistence and proliferative potential, T_EM_ cells rapidly produce inflammatory cytokines and traffic to peripheral tissues, and T_EMRA_ cells often exhibit heightened cytotoxicity and resistance to immunoregulatory control^15–17^. In autoimmune uveitis models, memory T cells accumulate within inflamed ocular tissue, sustaining recurrent inflammation long after initial antigen priming^18^. Clinically, resident memory T cells (T_RM_) have been identified in uveal tissue and aqueous humor of HLA-B27^+^ acute anterior uveitis patients^19,20^, while CD8^+^ T cell expansion marks the aqueous humor in Behçet’s uveitis^21^. These observations collectively suggest that memory T cells may play a similar role in BSCR, potentially contributing to persistent immune-mediated inflammation and the chronic, relapsing nature of the disease.

While T cells have been implicated in BSCR pathobiology, the contribution of specific memory subsets remains undefined. Peripheral blood studies report altered CD4^+^ and CD8^+^ effector function and dysregulation of the Th1/Th17 pathway in uveitis^5,22^. These findings support a role for adaptive immunity but fail to identify which antigen-experienced CD8^+^ T cell populations expand, their transcriptional identity, or their link to chronic disease behavior. Reliance on conventional flow cytometry-based immunophenotyping has left CD8^+^ T cell heterogeneity unresolved. Consequently, it remains unknown whether memory CD8^+^ T cell subsets harbor disease-associated programs reflecting chronic activation, cytotoxicity, or tissue homing, and whether these states enrich within CD8^+^ subsets. Understanding these functions is critical because memory T cells may mechanistically explain several unresolved hallmarks of BSCR: their long-lived nature could sustain persistent immune response; their capacity for rapid reactivation upon antigen re-encounter could contribute to recurrent inflammatory episodes; and their resistance to conventional immunotherapy may underlie the tendency for disease reactivation following withdrawal of such therapy^23^. Moreover, because memory CD8^+^ T cells are readily detectable in blood, they hold promise as accessible biomarkers of disease activity, progression, or treatment response. However, these possibilities remain unexplored in BSCR, leaving a mechanistic gap in understanding and potentially intervening this chronic, vision-threatening disease.

Recent advances in single-cell RNA sequencing (scRNA-seq) now offer an unprecedented opportunity to address these questions. Unlike bulk approaches, scRNA-seq captures immune heterogeneity at single-cell resolution, enabling identification of rare pathogenic subsets and reconstruction of distinct activation or differentiation states within T cell compartments^24,25^. A recent scRNA-seq study of peripheral blood mononuclear cells (PBMCs) from BSCR patients and healthy controls (HCs) revealed increased natural killer (NK) cell frequencies and an enhanced cytotoxic signature, yet it did not comprehensively examine T cell populations, leaving their role in BSCR largely unexplored^26^. Here, we address this gap by analyzing this publicly available scRNA-seq dataset from PBMCs of 12 BSCR patients and 12 HCs. Unsupervised clustering identified 15 major immune cell populations, and focused sub-clustering of the CD8^+^ T cell compartment resolved nine functionally distinct subsets. Strikingly, BSCR patients exhibited significant expansion of cytotoxic-like central memory (T_CM-CTL_) and effector memory (T_EM-CTL_) CD8^+^ T cells, marked by transcriptional upregulation of cytolytic effectors, pro-inflammatory cytokines, and exhaustion-associated genes. We performed weighted gene co-expression network analysis (WGCNA) and identified several cytotoxic hub genes and increased pro-inflammatory and type I interferon signaling. Ingenuity Pathway Analysis (IPA) further identified type I interferon-related upstream regulators, pointing to a dominant interferon-driven antiviral program. Together, these findings reveal that BSCR is defined by coordinated transcriptional reprogramming of CD8^+^ T_EM-CTL_ and T_CM-CTL_ cells into cytotoxic, inflammatory effector states, providing critical mechanistic insight into disease chronicity.

## 2. Materials and methods

### 2.2. Patient samples, Single-cell RNA sequencing data analysis, dimension reduction, clustering and visualization

We used previously published, publicly available scRNA-seq data originally published by Nath et al^26^ for the PBMCs from 12 HLA-A29+ BSCR patients and 12 healthy controls (NCBI SRA repository accession number PRJNA855114). In brief, the single-cell suspension of PBMCs was captured, and libraries were prepared using 10x Genomics Chromium Next GEM Single Cell 3’ library kit v3.116, according to the manufacturer’s protocol and sequenced on a NovaSeq 6000 DMA sequencer (Illumina), generating ∼160 M GEX reads per sample and ∼40 M ADT reads per sample. Raw fastq data were processed using Cell Ranger v6.0.0 with the GRCh38 genome assembly. After confirming the number of cells sequenced and the mean number of reads per cell, we used Cell Ranger to map the reads and generate gene-cell matrices. We performed quality control to calculate the number of genes, UMIs, and the proportion of mitochondrial genes for each cell, and filtered out cells with a low number of covered genes (gene count < 500) and high mitochondrial counts (mt-genes > 0.2) **(Fig. S1)**. The matrix was then normalized by library size. A general statistical test was then performed to calculate gene dispersion, base mean and cell coverage to build a gene model for performing Principal Component Analysis (PCA). Genes with the highest variance and high dispersion (dispersion > 1.5) were chosen (441 genes) for dimensionality reduction using iCellR R package (v1.5.5) (https://CRAN.Rproject.org/package=iCellR). Uniform Manifold Approximation and Projection (UMAP), and K-nearest-neighbor-based Network graph drawing Layout (KNetL) were performed. KNetL map has a zoom option that allows users to see more or less detail (more or fewer sub-populations in cell communities). The network layout used in KNetL map is a force-based layout (Fruchterman and Reingold, 1991) and the zoom option is for changing the force in the system. Force-directed graph drawing algorithms assign attractive (analogous to spring force) and repulsive forces (usually described as analogous to the forces in atomic particles) to separate all pairs of nodes. (Fruchterman and Reingold, 1991). The network analysis used in KNetL maps has long been used for single-cell analysis and clustering; here, the network layout nodes are extracted, and UMAP is performed to create the final plot, a KNetL map^27^. PhenoGraph clustering was then performed on the KNetL map results^28^. Marker genes were identified for each cluster and visualized in dot plots and heatmaps. The marker genes were then used to determine the cell types. Annotations were further refined manually based on list of established expression marker genes as well as cluster-specific markers obtained through differential expression analysis. Cell type proportions were calculated using all cells as the denominator and compared between groups using two-sided Wilcoxon’s rank-sum tests, and p-values were adjusted for multiple hypothesis testing using the Benjamini-Hochberg (BH) method.

### 2.5. Differential gene expression analysis

To identify differentially expressed genes (DEGs) between BSCR patients and HCs, we divided each identified cell type cluster by disease state. We then calculated DEGs between BSCR and HCs using the iCellR R package with (BH)-adjusted *P* value ≤ 0.05 and log2FC ≥ 0.1, detection in at least 25% of cells within the cluster of interest (pct.1 >0.25) and a minimum difference in detection rate of 20% compared to other clusters (pct.1-pct.2>0.20).

### 2.3 Functional enrichment analysis

To determine the functional enrichment or depletion of pathways associated with DEGs in each cell type, we performed pathway analyses. Using DEGs between BSCR and HCs, we performed functional enrichment tests using Gene Set Enrichment Analysis (GSEA) function of ClusterProfiler package v4.4^29^. The databases queried for GSEA analysis included MSigDB, all three gene ontologies, and the Hallmark GSEA pathways datasets. Pathways with (BH)-adjusted *P* value ≤ 0.05 were considered significant. GSEA plots were made using the gseaplot2 function of ClusterProfiler.

### 2.4. Interferon and cytolytic signature scoring

To measure interferon signaling and cytolytic function scores, we used the function AddModuleScore() of the R package Seurat (v.4.1.0) and scored cells for the following gene sets, respectively: (a) *ISG15, IFI6, IFI27, IFI44L, MX1, STAT1, MX2, OAS1, OASL, EIF2AK2, IFIT1, IFIT2* and *IFIT3*^30^, (b) *PRF1, NKG7, GZMA, GZMK, GZMB, GZMH, CST7, CTSW, KLRK1, CCL5, FGFBP2, XCL1, XCL2* and *IFNG*. Signature activity was compared between groups of cells using Wilcoxon’s rank-sum test and (BH)-adjusted *P* values ≤ 0.05.

### 2.6. Ingenuity Pathway Analysis

Ingenuity Pathway Analysis (IPA; QIAGEN) was performed to identify enriched canonical pathways and predicted upstream regulators among differentially expressed genes in clusters 3, 7, and 9. Genes were sorted as per experimental *p* value were included, together with their corresponding fold-change values were uploaded. For IPA analysis, 2,119, 1,691, and 1,736 input genes from clusters 3, 7, and 9, respectively, were uploaded; of these, 1,866, 1,490, and 1,579 genes were successfully mapped to the Ingenuity Knowledge Base. IPA Core Analysis was performed using Homo sapiens as the selected species, with no tissue or cell-type restrictions. Canonical pathway enrichment was assessed using Fisher’s exact test, and pathways with Benjamini–Hochberg (BH)-adjusted *P* values ≤ 0.05 were considered statistically significant. IPA activation z-scores were used to predict activation or inhibition of canonical pathways and upstream regulators. Results were visualized as plots of significantly enriched canonical pathways.

### 2.7. Weighted gene co-expression network analysis (WGCNA)

WGCNA was performed in R (WGCNA package)^31, 32^ to investigate coordinated transcriptional patterns and identify shared biological functions in CD8⁺ T cells from BSRC patients and healthy controls. The normalized log-counts-per-million (logCPM) expression matrix, comprising 36,601 genes across 10,574 cells, was aggregated into a pseudobulk expression matrix containing 36,601 genes across 24 samples (12 BSCR and 12 HCs), organized as samples × genes. These genes were further filtered based on expression variability, retaining the top 25% (18,300 genes) with the highest variance across samples. Sample and gene quality were assessed using the goodSamplesGenes function. A signed co-expression network was constructed using biweight midcorrelation (bicor) to quantify pairwise gene expression correlations. The correlation matrix was converted into a weighted adjacency matrix using a soft-thresholding power of 13, selected based on a scale-free topology fit index greater than 0.85. The adjacency matrix was subsequently transformed into a topological overlap matrix (TOM) and TOM dissimilarity was calculated as 1−TOM. Genes were hierarchically clustered using average linkage based on TOM dissimilarity, followed by dynamic tree cutting (minimum module size = 30). Modules were merged based on eigengene similarity using a cut height of 0.20, and genes assigned to the grey module were excluded from downstream analyses. This analysis identified 29 distinct co-expression modules. Module eigengenes, defined as the first principal component of the expression profiles of genes within each module, were calculated to represent module-level expression patterns. Associations between module eigengenes and BSCR status were evaluated using Pearson correlation coefficients, with corresponding correlation *P* values used to assess statistical significance. To prioritize BSCR-associated co-expression modules, we calculated module-trait correlations, the number and proportion of DEGs, mean absolute module membership (*k*ME), and module size. We first converted all scores to their respective z-scores and then combined them into integrative composite scores for each module. DEGs were defined using (BH)-adjusted *P* values ≤ 0.05. Module DEG counts and proportions were determined by intersecting module gene lists with the DEG list. Modules without DEGs and the unassigned grey module were excluded from prioritization. The remaining modules were ranked using the standardized composite score incorporating the absolute module–trait correlation, DEG representation, mean absolute module membership (*k*ME; defined as the correlation between a gene’s expression profile and the module eigengene), and module size. We selected the top 10 modules for visualization and further investigation.

To prioritize key drivers within the white module, genes were evaluated using gene significance, *k*ME and intramodular connectivity (*k*Within). Specifically, the expression matrix for all genes assigned to the prioritized module was extracted to compute a module-specific TOM using the previously determined soft-thresholding power. Genes were ranked by *k*Within, and the top 30 genes were selected as candidate hubs. Genes exhibiting both high *k*Within and strong *k*ME were identified as leading hub genes, with the highest-ranking *k*Within gene designated as the most highly connected intramodular hub. A module-specific co-expression network of these top 30 TOM-derived hub genes was then constructed and visualized in R using the igraph and ggraph packages with a Fruchterman–Reingold force-directed layout. Edge widths were scaled to pairwise TOM similarity, and node size and color were mapped to *k*Within to highlight the most central hubs. Gene Ontology (GO) Biological Process enrichment analysis was performed using the clusterProfiler R package, and terms with a (BH)-adjusted *P* values ≤ 0.05 were retained for downstream interpretation. To minimize term redundancy and extract overarching biological themes, enriched GO terms were consolidated using the rrvgo R package. Pairwise semantic similarity was computed against the GO annotation database and representative parent terms were selected using enrichment significance scores defined as −log_10_(adjusted *P* value).

### 2.8. Statistical analysis

All analyses were performed using iCellR package, R statistical software (v4.6.2) and GraphPad Prism version 10. All statistical significance between the groups was determined using a Wilcoxon rank-sum test and corrected with the Benjamini-Hochberg method unless otherwise mentioned in the figure legends. Significance set at * p ≤ 0.05; ** p ≤ 0.01; *** p ≤ 0.001; ns, not significant. Error bars represent the mean ± SEM, as indicated in the figure legends.

## 3. Results

### 3.1. scRNA-seq of PBMCs reveals 15 distinct immune cell clusters.

Changes in immune cell composition in circulating PBMCs have been linked to BSCR. Here, we analyzed publicly available scRNA-seq data from PBMCs of 12 patients with BSCR and 12 HCs obtained from the NCBI SRA repository (accession no. PRJNA855114)^26^. After quality control, 62,920 PBMCs were retained for analysis, including 30,602 cells from BSCR samples and 32,318 cells from HCs samples, and were analyzed using the iCellR package^33,34^ (**Fig. 1A** and **Table S1**). Unsupervised clustering with the k-nearest-neighbor-based network graph drawing layout (KNetL) improved resolution of complex cellular communities and identified 15 immune cell clusters, which were manually annotated based on canonical marker gene expression **(Fig. 1B and 1C, Fig. S2A**).

**Fig 1.**
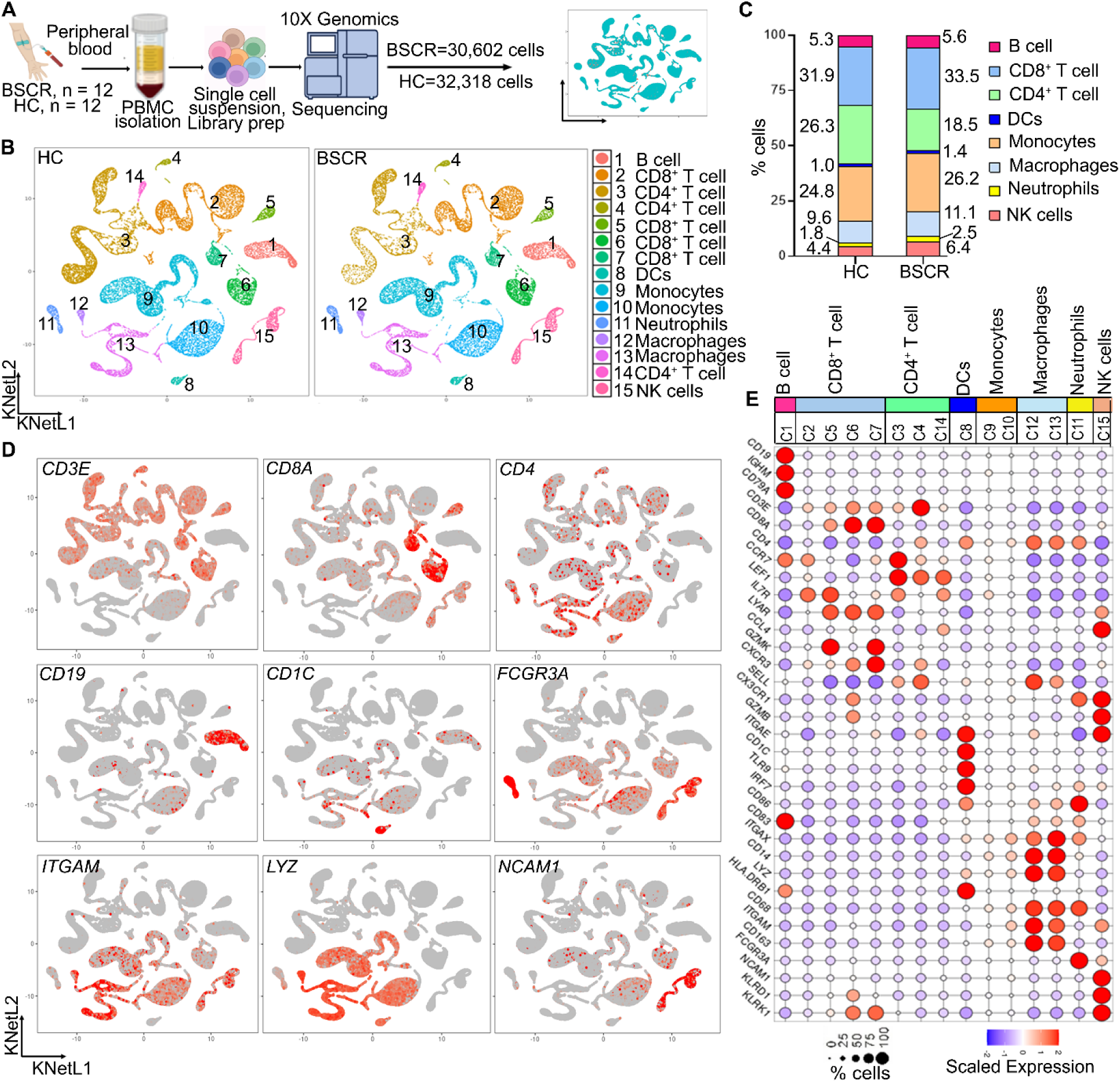
Single-cell transcriptomic profiling of PBMCs from BSCR patients and healthy controls. **(A)** Schematic overview of the experimental workflow. scRNA-seq data from PBMCs of 12 BSCR patients and 12 HCs were analyzed. Following quality control and filtering, 30,602 and 32,318 cells from BSCR and HCs, respectively, were analyzed. **(B)** Unsupervised clustering based on gene expression identified 15 clusters, as visualized by a KNetL plot. Clusters were annotated into 9 major immune cell types based on canonical marker expression: C1 – B cells; C2, 5, 6, 7 – CD8⁺ T cells; C3, 4, 14 – CD4⁺ T cells; C8 – DCs; C9 – monocytes; C10 – monocytes; C11 – neutrophils; C12, 13 – macrophages; C15 – NK cells. **(C)** Bar plot compares the relative proportions of immune cell populations between BSCR and HCs. **(D-E)** KNetL plot **(D)** and dot plot **(E)** display the marker gene expression used for cell-type annotation. See also Fig. S1 and S2.

Out of the 15 clusters, seven were T cell clusters expressing *CD3E* (clusters C2, 3, 4, 5, 6, 7, and 14). Among these, C2, 5, 6, and 7 showed elevated *CD8A* expression, consistent with CD8^+^ T cells, whereas C3, 4, and 14 expressed *CD4*, consistent with CD4^+^ T cells (**Fig. 1D** and **Table S2**). C1 was identified as B cells based on expression of the canonical marker, *CD19*. We defined monocytes C9 and C10 by elevated ITGAM expression, whereas macrophages C12 and C13 showed high *LYZ* expression. The small dendritic cells (DCs) cluster C8 was characterized by upregulated *CD1C* expression. We annotated C11 as neutrophils based on elevated *FCGR3A* expression and identified C15 as NK cells by *NCAM1* expression. Overall, the relative proportions of global immune cell populations were not statistically significant and were comparable between BSCR and HC samples (**Fig. 1E** and **Fig. S2B**).

### 3.2. CD8^+^ T cells in BSCR are associated with inflammatory and exhausted states

Because BSCR is strongly associated with *HLA-A29*, which encodes MHC class I molecule that presents antigenic peptides to CD8^+^ T cells, we next focused on the CD8^+^ T cell compartment to further define its heterogeneity and disease-associated transcriptional changes. Unsupervised sub-clustering of CD8^+^ T cells identified 9 distinct CD8 sub-clusters, as shown by uniform manifold approximation and projection (UMAP) (**Fig. 2A** and **Fig. S3**). CD8^+^ T cell sub-clusters were annotated based on canonical marker expression profiles **(Fig. 2B** and **Table S3)**. C1, 2, 3, 8, and 9 showed high expression of genes associated with naïve and memory T cell states, including *CCR7, LEF1, IL7R,* and *SELL*. C1 was distinguished by particularly strong expression of *LEF1* and *SELL*, which encodes L-selectin (CD62L), a hallmark of naïve T cells. C2, 3, 8, and 9 expressed *TCF7*, which encodes the transcription factor TCF-1 and is linked to stem-like memory potential. Among these, C2 and C9 showed higher *TCF7* expression compared to C8 and C3, supporting their classification as central memory (T_CM_), whereas C8 and C3 were defined as effector memory (T_EM_)^35^. However, C9 and C3 also expressed genes such as *GZMK, GNLY, CTSA,* and *NKG7*, indicating a cytotoxic-like transcriptomic state. Hence, C9 is defined as cytotoxic-like central memory (T_CM-CTL)_ and C3 was designated as cytotoxic-like effector memory (T_EM-CTL_). C5 displayed a gene expression profile characteristic of cytotoxic T cells (T_CTL_), featuring high levels of *CCL5, PRF1, GZMB* and *GZMK*. Both C6 and C7 expressed high levels of *CX3CR1*, a marker for terminal effector memory re-expressing CD45RA (T_EMRA_), but C7 expressed increased levels of *CCL5*^36^. Therefore, we annotated C6 and C7 as T_EMRA_ and cytotoxic-like T_EMRA_ (T_EMRA-CTL_), respectively. C4 displayed high expression of mucosal-associated invariant T (MAIT) cell markers, SLC4A10, KLRB1 (encoding CD161), and IL7R (encoding the interleukin-7 receptor, IL-7R).

**Fig. 2.**
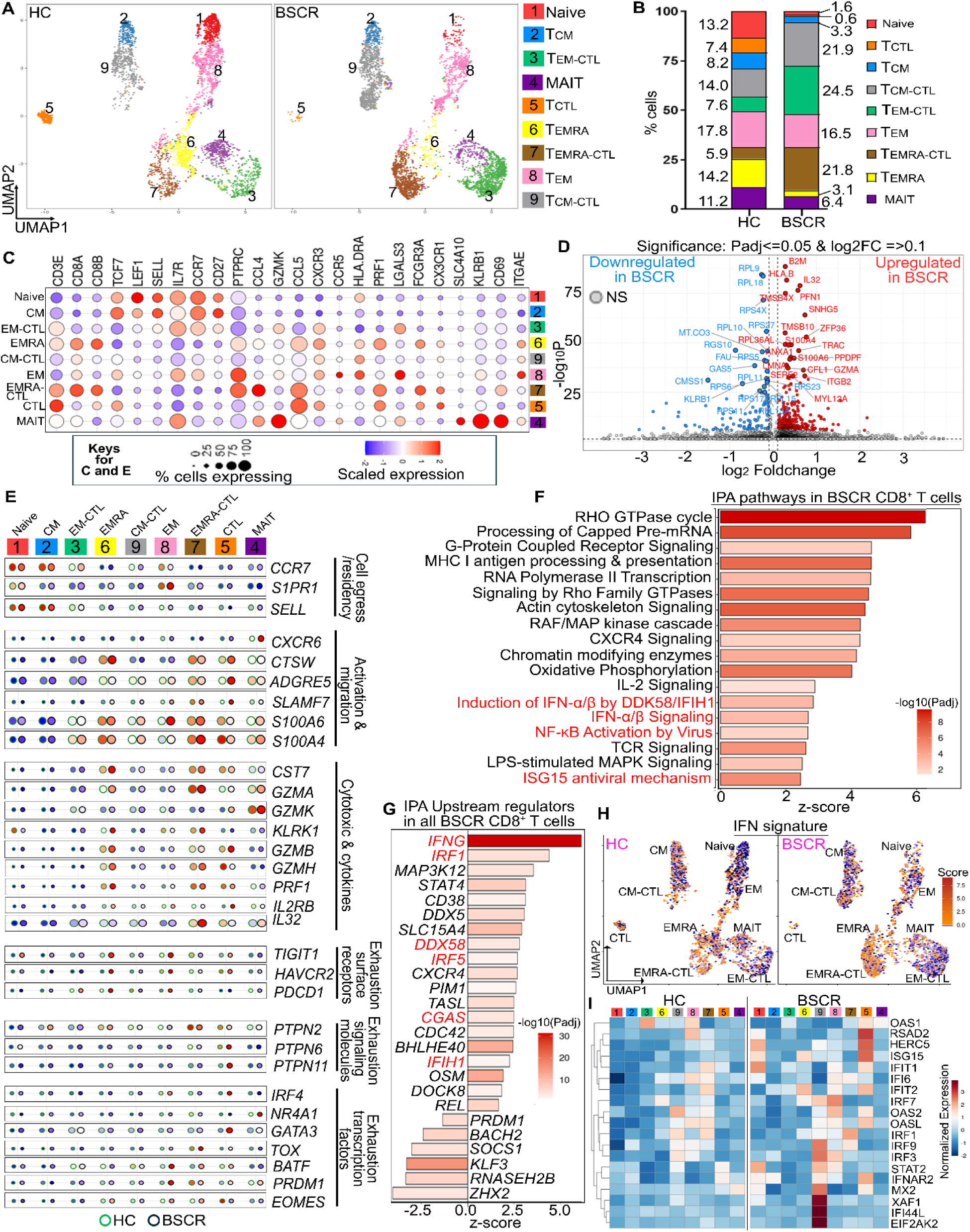
Sub-clustering shows the heterogeneity within the memory CD8⁺ T cell population in BSCR and HCs. (**A)** Unsupervised sub-clustering of CD8+ T cells identified nine CD8⁺ T cell sub-clusters in BSCR and HCs. **(B)** Bar graph shows the relative frequencies of each CD8⁺ T cell subset in BSCR and HCs. **(C)** Dot plot shows the canonical marker genes used to define CD8⁺ T-cell subsets. **(D)** Volcano plot shows the differentially expressed genes (DEGs) in BSCR versus HCs for all CD8⁺ T cells. **(E)** Dot plots of expression profiles of genes that regulate CD8^+^ T cell egress/residency, activation/migration, cytotoxicity/cytokines; genes related to exhaustion-associated surface receptors, exhaustion-related signaling molecules and transcription factors. **(F)** Ingenuity Pathway Analysis (IPA) of DEGs in BSCR shows 18 significantly enriched canonical pathways in CD8⁺ T cells. **(G)** Selected 25 upstream regulators of DEGs in all CD8^+^ T cells of BSCR and HCs using the IPA regulator database. **(H)** UMAP shows IFN stimulation signature scores in all CD8⁺ T cell subsets. **(I)** Heatmap of expression (scaled mean expression) of IFN-stimulated genes (ISGs) across CD8⁺ T cell subsets in BSCR and HCs. Genes in (D) were considered significant if the adjusted P value (Padj) was ≤0.05. Pathway and upstream regulator significance (F & G) was calculated using a right-tailed Fisher’s exact test, and significance was adjusted using the Benjamini-Hochberg method. See also Fig. S3 and S4.

Comparison of subset frequencies showed a marked shift in CD8^+^ T cell composition in BSCR patients compared to HC **(Fig. 2C** and **Fig. S4A** and **Table S4)**. BSCR patients exhibited significantly increased proportions of T_CM-CTL_ (> 1.5-fold increase) and T_EM-CTL_ (>3-fold increase) cells, whereas naïve cells dropped nearly 10-fold from 13.2% to 1.6% on average) and T_CTL_ populations were reduced, although not statistically significant due to patient-to-patient variation **(Fig. S4B)**. This redistribution indicates a disease-associated skewing of the CD8^+^ T cell compartment toward cytotoxic-like central and effector memory states.

We further analyzed whether changes in CD8^+^ T cell frequencies relate to gene expression that might indicate activation and cytotoxic states. We analyzed the DEGs in all CD8^+^ T cells between BSCR and HCs using DESeq2 and identified 292 significantly upregulated and 130 significantly downregulated DEGs in BSCR compared with HCs (padj ≤ 0.05). Several of the top upregulated DEGs in BSCR included cytotoxic and inflammatory molecules such as *IL32* and *GZMA*, and cytoskeletal rearrangement and cell motility genes like *CFL2, S100A4, S100A6, ANXA1* and *PFN1*. The top downregulated DEGs are mostly associated with protein translational machinery, including components of the 60S (*RPL9, RPL18* and *RPL10)* and 40S (*RPS27, RPS4X,* and *RPS5)* ribosomal subunits, indicating translationally quiescent states **(Fig. 2D** and **Table S5)**. Ingenuity Pathway Analysis (IPA) of the significant DEGs in CD8^+^ T cells further supported a heightened inflammatory state in BSCR. By IPA, we identified enrichment of pathways related to actin cytoskeleton signaling, oxidative phosphorylation, IL-2 signaling and pathways related to antiviral immune activation like IFN-α/β signaling, NF-κB activation by viruses, and ISG15 antiviral mechanisms **(Fig. 2E)**. Upstream regulator analysis predicted activation of both type I (*IRF1, STAT4, CD38, DDX58, CXCR4,* and *IFIH1)* and type II (*IFNG* and *IRF1*) interferon (IFN)-related regulators and strong NF-κB signaling signature (*CD38, CXCR4, PIM1, BHLHE40* and *REL*) **(Fig. 2F)**. Consistent with these findings, interferon response scoring demonstrated a significantly enhanced IFN signature in BSCR CD8^+^ T cells, most prominently within T_CM-CTL_, T_EM-CTL_ and T_EMRA-CTL_ subsets **(Fig. 2G)**. Heatmap analysis confirmed increased expression of multiple type I IFN-stimulated genes (ISGs), including *OAS1, RSAD2, IFI6, ISG15, IFIT3, IRF7,* and *MX2,* in BSCR relative to HCs, indicating a response to viral mimicry **(Fig. 2H)**. Together, these data indicate that the CD8^+^ T cell compartment in BSCR is skewed toward cytotoxic differentiation and is characterized by prominent interferon and inflammatory signaling, supporting a central role for dysregulated CD8^+^ T cell responses in BSCR pathogenesis.

To further define disease-associated alterations across CD8^+^ T cell subsets in BSCR, we analyzed expression of T cell function-related genes, including genes regulating T cell egress/residency, T cell activation/migration, cytotoxic/cytokine production, and T cell exhaustion. The CD8^+^ T cells from BSCR patients expressed lower levels of transcripts that regulate T cell egress from lymphoid organs (*CCR7, S1PR1, SELL*) and higher levels of activation/cytotoxic and cytokine-related transcripts (*CTSW, S100A6, S100A4, SLAMF7, CST7, GZMK, GZMB, PRF1, IL32*). In parallel, the exhaustion-related genes (*TIGIT1, PDCD1, HAVCR2, BATF* and *EOMES*) are also upregulated in CD8^+^ T cells in BSCR patients compared to HCs, indicating chronic antigenic exposure **(Fig. 2I)**. Altogether, these data suggest that CD8^+^ T cell activation and cytotoxicity, cytokine production and exhaustion functions are markedly dysregulated in BSCR patients.

### 3.3. CD8^+^ T cells in BSCR acquire a cytotoxic-like transcriptional identity

We next performed WGCNA to investigate coordinated transcriptional patterns and identify shared biological functions in CD8^+^ T cells from BSCR and HCs^31,37^. Using a soft-thresholding power of 13 based on scale-free topology fit index >0.85 (**Fig. S5A**), we identified 29 distinct co-expression modules through TOM dissimilarity-based hierarchical clustering, dynamic tree cutting, and module merging (**Fig. 3A** and **Fig. S5B**). To prioritize co-expression modules associated with disease status, we integrated module-trait associations, DEG representation, mean absolute module membership (*k*ME), and module size into a composite score. The white module had the highest composite score among the evaluated modules, making it the highest-priority BSCR-associated module for further investigation (**Fig. 3B** and **Fig. S5C**). Module membership, representing the correlation between each gene and the module eigengene, was also used to rank hub genes. The white module contained a prominent group of cytotoxicity-associated genes. Among these *PRF1, NKG7, CD160, CX3CR1, ZBP1, SPON2, ADGRG1,* and *NMUR1* emerged as the top 8 significant hub genes, exhibiting high intramodular connectivity (*k*Within) and strong module membership (*k*ME>0.65) (**Fig. 3C**). Notably, *PRF1, NKG7,* and *CX3CR1* were among the highly connected genes, highlighting their central position within this disease-associated co-expression module.

**Fig. 3.**
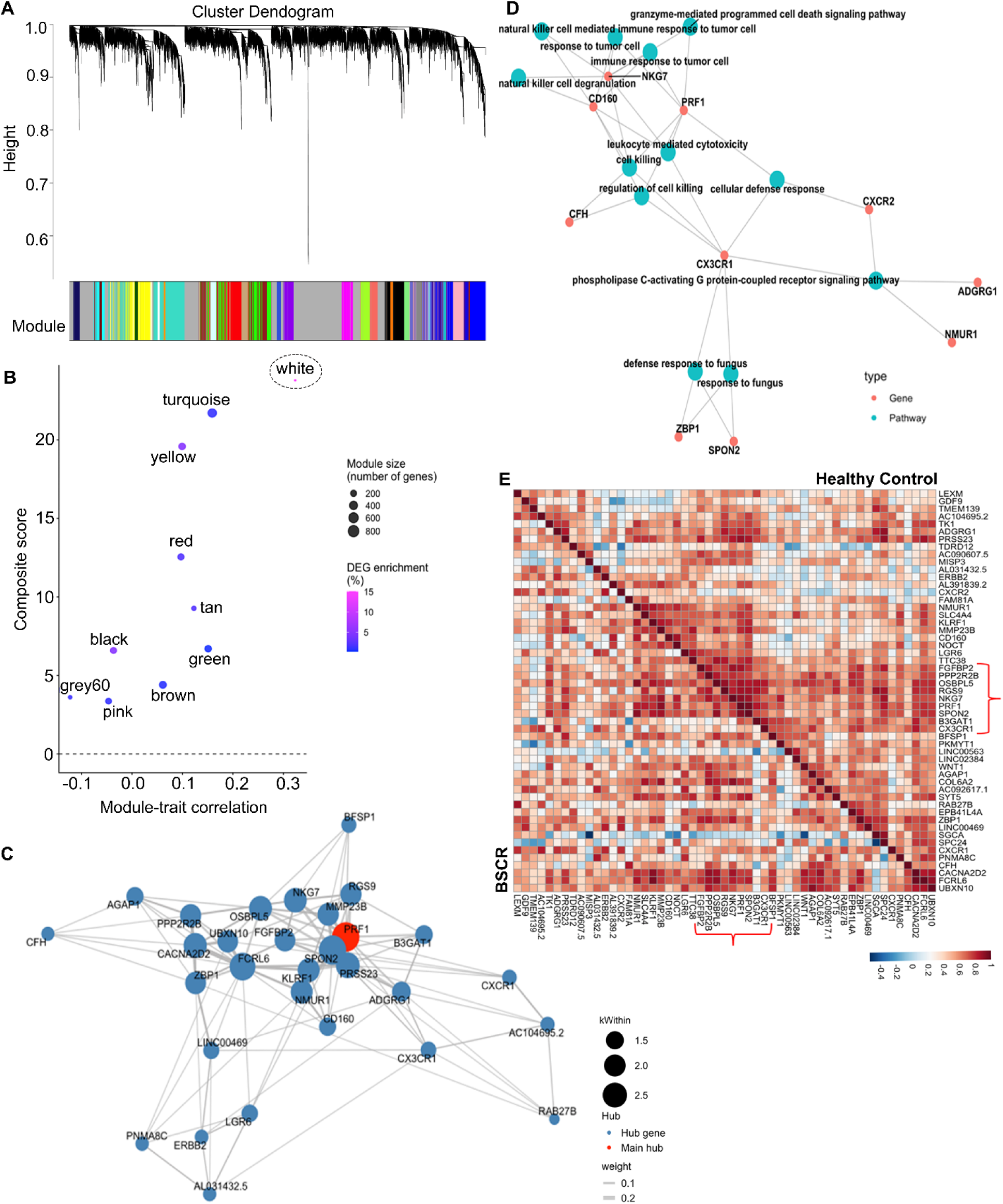
WGCNA analysis and hub-gene identification in CD8^+^ T cells in BSCR. **(A)** Hierarchical clustering dendrogram of genes based on topological overlap, with dynamic tree cutting used to define co-expression modules. The color bar below indicates the assigned module for each gene. **(B)** Module prioritization plot showing the relationship between module-trait correlation and module significance score. The white module showed the strongest overall associations. **(C)** Protein–protein interaction network of candidate genes from the white module shows highly connected hub genes, with *PRF1* as the top hub gene (red). **(D)** Functional enrichment network of genes in the white module. The network highlights the enrichment of immune– and cytotoxicity-related processes. **(E)** Correlation heatmap of genes in the white module in BSCR vs HCs. The highlighted cluster denotes a tightly co-expressed gene subset centered around the hub genes identified in the network analysis. See also Fig. S5.

GO enrichment analysis of the prioritized white module further revealed significant enrichment for NK cell-mediated immune response and degranulation, granzyme-mediated programmed cell death signaling, regulation of cell killing, and leukocyte-mediated cytotoxicity and phospholipase C-activating G protein-coupled receptor signaling (**Fig. 3D** and **Fig. S5D**). We next examined the gene-gene correlation structure within the white module to assess differences in transcriptional coordination between BSCR patients and HCs **(Fig. 3E)**. Compared with HCs, BSCR patients showed a markedly altered correlation pattern, indicating changes in coordinated gene expression within this module. Several prominent changes involved the hub genes *PRF1, NKG7*, and *CX3CR1*, highlighting their centrality within the cytotoxicity-associated network. Collectively, these findings identify a disease-associated cytotoxic gene co-expression module in BSRC CD8⁺ T cells, characterized by highly connected immune effector genes, enrichment of cell-killing and cytotoxicity-related biological processes, and altered transcriptional coordination.

### 3.4. Cytotoxic-like central and effector memory CD8^+^ T cells exhibit increased cytotoxic and inflammatory programs

Because CD8^+^ T cell subsets in BSCR were enriched for cytotoxic populations, we next examined the two cytotoxic memory subsets, T_EM-CTL_ (C3) and T_CM-CTL_ (C9), in greater detail. Both subsets were significantly more abundant in BSCR than in HCs (**Fig. 4A**). To define the molecular changes underlying this expansion in BSCR, we performed DEG analysis and identified 121 and 165 DEGs in T_EM-CTL_ and T_CM-CTL_ cells, respectively. The T_EM-CTL_ and T_CM-CTL_ cells in BSCR shared 7 upregulated DEGs (*CD8B, ITGB2, HCST, HLA.B, CYBA, TMSB10* and *RPS14*) and 3 downregulated DEGs expressing ribosomal transcripts (*RPS21*, *RPL38*, and *RPS29)* (**Fig. 4B** and **Table S6**). The violin plot shows that 4 shared DEGs (ITGB2, HCST, TMSB10, and CYBA) are significantly (*Padj* ≤ 0.05) upregulated in both T_EM-CTL_ and T_CM-CTL_ cells (**Fig. 4C**), supporting enhanced activation, adhesion, and oxidative/inflammatory functions in these memory cell subsets. The volcano plot shows that the upregulated DEGs (*ZFP36, TRAC, CTSA, LTB, CST7*, and *JUN)* in T_EM-CTL_ are those associated with T cell activation, cytotoxicity, antigen responsiveness, and inflammatory signaling, whereas downregulated DEGs are enriched for ribosomal and housekeeping transcripts (**Fig. 4D**). Similarly, the T_CM-CTL_ cells exhibited increased expression of DEGs involved in activation– and cytolytic-functions, including *NKG7, CCL5, GNLY, GZMH*, and mitochondrial transcripts (*MT. ND4L and MT. ATP8*) with decreased expression of several ribosomal genes (**Fig. 4E**). Overall, both memory subsets showed transcriptional changes consistent with a shift toward activated and cytolytic-like states in BSCR.

**Fig. 4.**
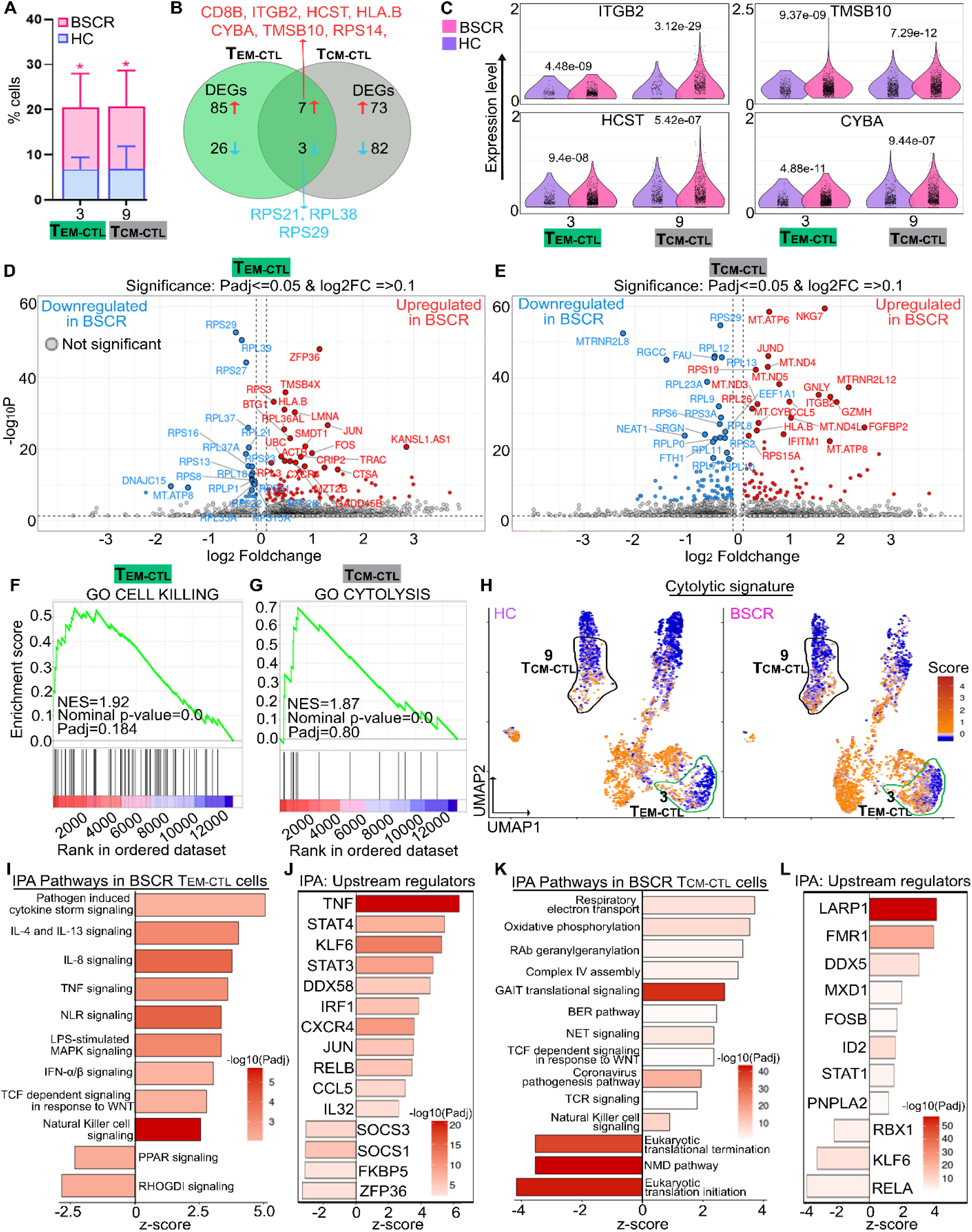
Cytotoxic-like transcriptional state in CD8⁺ T_EM-CTL_ and T_CM-CTL_ cells in BSCR. (**A**) Bar graph shows the proportion of T_EM-CTL_ (C3) and T_CM-CTL_ (C9) cells among total CD8⁺ T cells in HCs and BSCR patients. **(B)** Venn diagram summarizing DEGs (Padj ≤ 0.05, log_2_fold change ≥ 0.1) between BSCR and HC within CD8^+^ T_EM-CTL_ and T_CM-CTL_ populations. **(C)** Violin plots showing expression of selected shared DEGs in T_EM-CTL_ and T_CM-CTL_ subsets from BSCR. **(D-E)** Volcano plots of DEGs in BSCR compared to HC T_EM-CTL_ (D) and T_CM-CTL_ (E) cells. Genes represented by blue dots are significantly downregulated in BSCR, whereas those represented by red dots are significantly upregulated. **(F-G)** Gene set enrichment analysis (GSEA) of GO terms “Cell killing” (F) and “Cytolysis” (G) in CD8^+^ T_EM-CTL_ and T_CM-CTL_ subsets, respectively. **(H)** UMAP shows cytolytic signature scores in all CD8^+^ T_EM-CTL_ and T_CM-CTL_ subsets in BSCR and HCs. **(I)** IPA of DEGs in BSCR shows 18 significantly enriched canonical pathways in CD8⁺ T_EM-CTL_ cells. **(J)** Selected 15 upstream regulators of DEGs in CD8^+^ T_CM-CTL_ cells of BSCR and HCs using the IPA regulator database. **(K-L)** IPA canonical pathways (K) and upstream regulators (L) in BSCR T_CM-CTL_ cells. Statistical significance for (A) was determined using unpaired t-test and error bars represent the mean ± SEM, *p* ≤0.05. Significance in (C) was determined by the Wilcoxon rank-sum test. Genes in (D and E) were considered significant if the adjusted P value (Padj) was ≤0.05. The significance of pathways and regulators (I, J, K, and L) was calculated using a right-tailed Fisher’s exact test, and significance was adjusted using the Benjamini-Hochberg method. See also Fig. S6.

Furthermore, to determine whether these transcriptional changes translated into enhanced cytolytic function, we performed gene set enrichment analysis (GSEA) of the significant DEGs. In BSCR, CD8^+^ T_EM-CTL_ and T_CM-CTL_ cells showed enrichment of GO terms for cell killing and cytolysis, respectively (**Fig. 4F-G** and **Fig. S6**). Nonetheless, the cytolytic signature score indicates that both T_EM-CTL_ and T_CM-CTL_ subsets in BSCR have higher cytolytic activity compared to HCs (**Fig. 4H**). Ingenuity Pathway Analysis (IPA) further demonstrates inflammatory and immune activation pathways in the BSCR T_EM-CTL_ cells, including cytokine storm signaling, IL-4/IL-13-, TNF-, NLR-, NF-κB-, IFNα/β– and NK cell-signaling (**Fig. 4I** and **Table S7**). Upstream regulator (UR) analysis predicted activation of multiple pro-inflammatory and antiviral transcriptional regulators, including *TNF*, *STAT4*, *KLF6*, *DDX58*, *IRF1*, *CXCR4*, *RELB*, and *IL32*, with inhibition of genes that suppress inflammation, such as *SOCS3* and *SOCS1* (**Fig. 4J**). Similarly, IPA of DEGs in T_CM-CTL_ cells showed significant enrichment of respiratory electron transport, oxidative phosphorylation, complex IV assembly, NET signaling, T cell receptor (TCR) signaling and TCR-dependent inositol phosphate metabolism, coronavirus pathogenesis and NK cell signaling (**Fig. 4K**). UR analysis identified transcriptional regulators such as *LARP1, FMR1, DDX5, MXD1, FOSB, STAT1* and *ID2* that control metabolism and inflammatory signaling (**Fig. 4L**). NK cells (CD8^bright^CD244^bright^) were strongly associated with BSCR in the original manuscript^26^ and our IPA identified NK cell signaling in both T_EM-CTL_ and T_CM-CTL_ as a prominent pathway, further validating our analysis. Altogether, these data show that in BSCR, both CD8^+^ T_EM-CTL_ and T_CM-CTL_ subsets exhibit increased expression of genes associated with activation, adhesion, cytotoxicity, and inflammatory signaling, along with pathway-level evidence of enhanced cytolytic-like function.

## 4. Discussion

BSCR is among the most immunogenetically restricted inflammatory diseases known, yet the cellular mechanisms by which HLA-A29 carriage leads to chronic, vision-threatening ocular autoimmunity remain incompletely understood. Although our scRNA-seq analysis identified differences in both CD4^+^ and CD8^+^ T cell compartments, we focused on CD8^+^ T cells because HLA-A29 is an MHC class I molecule that presents antigen primarily to CD8^+^ T cells, supporting their central mechanistic relevance to disease pathogenesis. We therefore comprehensively characterized the circulating CD8^+^ T cell landscape in BSCR, revealing selective expansion and coordinated transcriptional reprogramming of T_EM-CTL_ and T_CM-CTL_ subsets. These findings provide mechanistic insight into how antigen-experienced CD8^+^ T cells may sustain chronic inflammation and recurrent retinal injury in BSCR.

### CD8^+^ T_EM-CTL_ and T_CM-CTL_ subsets expand in BSCR

Our analysis shows that CD8^+^ T_CM-CTL_ and T_EM-CTL_ cells expand in BSCR patients compared with HCs, indicating that cytotoxic-like memory CD8^+^ T cells are a conserved pathogenic feature across autoimmune diseases. These expanded T_CM-CTL_ and T_EM-CTL_ subsets in BSCR retained high *TCF7* expression while simultaneously upregulating cytolytic effector molecules, suggesting an altered state that combines stem-like longevity with effector capability^35^. Such bifunctional memory states have been described in chronic viral infections and tumor-infiltrating lymphocyte populations, where TCF1^+^ progenitor-like cells give rise to cytotoxic progeny that sustain immune pressure over extended time periods^38^. In BSCR, these subsets may represent a self-replenishing reservoir of cytotoxic T cells capable of repeatedly targeting retinal or choroidal antigens, providing a cellular basis for the relapsing disease course. This CD8^+^ memory skewing pattern is consistent with antigen-driven clonal expansion and differentiation, as reported in chronic autoimmune conditions like rheumatoid arthritis (RA), where expanded CD8^+^ effector memory T cells in synovial tissue and peripheral blood contribute to joint inflammation through perforin– and granzyme-mediated cytotoxicity^39,40^. In autoimmune uveitis, CD8^+^ T cells have been detected in inflamed ocular tissue, aqueous humor, and vitreous, and recent studies have shown resident memory T cells in the uveal tissue of patients with HLA-B27^+^ acute anterior uveitis^19,41^.

### CD8^+^ T_EM-CTL_ and T_CM-CTL_ cells are reprogrammed toward cytotoxic states in BSCR

Our analyses show that DEGs in both T_CM-CTL_ and T_EM-CTL_ subsets expressed high levels of cytolytic genes such as *NKG7, GZMH, GNLY* and *PRF1*, as well as activation and adhesion molecules including *ITGB2, HCST* and *CYBA*. NKG7 is a granule membrane protein that facilitates cytotoxic granule exocytosis, and its upregulation, alongside perforin and granzymes, indicates that CD8^+^ T_CM-CTL_ and T_EM-CTL_ cells are poised for activation and cell killing. Notably, *ITGB2* encodes the β2 integrin subunit CD18, which mediates firm adhesion to activated endothelium and facilitates tissue infiltration. Upregulation of ITGB2 in circulating memory T_CM-CTL_ and T_EM-CTL_ subsets may therefore reflect an enhanced capacity for homing to inflamed ocular tissues, consistent with the known trafficking of effector T cells across the blood-retinal barrier during uveitis flares^42^. *CYBA*, encoding the p22phox subunit of NADPH oxidase, was among the shared upregulated genes in both T_CM-CTL_ and T_EM-CTL_ subsets. CYBA is a critical component of the reactive oxygen species (ROS)-generating machinery, and its upregulation has been implicated in tissue damage in several autoimmune conditions, including RA and inflammatory bowel disease, and may contribute to retinal injury in BSCR^43,44^. Similarly, *HCST*, encoding the DAP10 adaptor protein, amplifies activating signals downstream of NKG2D and other cytotoxic receptors, potentially lowering the activation threshold of CD8^+^ T_CM-CTL_ and T_EM-CTL_ cells in response to stress-induced ligands expressed by inflamed retinal tissue^45^. The expanded memory subsets in BSCR show reduced ribosomal gene expression, as observed in terminally activated, metabolically reprogrammed T cells, and have been interpreted as a transcriptional signature of effector commitment accompanied by decreased translational reserve^46^.

### Interferon signaling as a central BSCR-associated program

Across our analyses, we consistently found enrichment of type I and II IFN signaling pathways in BSCR CD8^+^ T cells. ISGs including *OAS1, RSAD2, IFI6, ISG15, IFIT3, IRF7* and *MX2* were broadly upregulated, and upstream regulator analysis predicted activation of *IRF1, STAT4, DDX58,* and *IFIH1*. This type I IFN-driven transcriptional state was most prominent in T_CM-CTL_, T_EM-CTL_ and T_EMRA-CTL_ subsets, suggesting that cytotoxic memory populations are disproportionately engaged by IFN signaling in BSCR. Enhanced IFN signatures have been described in the blood and affected tissues of patients with several systemic autoimmune and inflammatory diseases, including systemic lupus erythematosus, RA, dermatomyositis, Sjögren’s disease, and systemic sclerosis^47–50^. Whether this IFN program reflects a primary pathogenic driver or a secondary consequence of chronic immune activation in BSCR remains to be determined, but its consistent association with cytotoxic memory subsets points to a potentially targetable signaling axis.

### The hub genes in CD8^+^ T cells in BSCR encode key cytolytic molecules

The three hub genes identified by WGCNA include *PRF1, NKG7* and *CX3CR1*, collectively reflecting a cytotoxic and tissue-surveillance transcriptional program. *PRF1* encodes perforin, and *NKG7* encodes natural killer cell granule protein 7, which controls perforin release, indicating their critical role in tissue destruction^51^. Increased expression of CX3CR1, the receptor for the chemokine fractalkine (CX3CL1), on the CD8^+^ T_CM-CTL_ and T_EM-CTL_ subsets indicates enhanced patrolling behavior along the vascular endothelium. One study has shown a CX3CR1^+^ DC subset in the inflamed eyes of patients with non-infectious uveitis^37^. CX3CL1 is also expressed on inflamed retinal vasculature, and CX3CR1-expressing CD8^+^ T cells have been detected in ocular inflammatory conditions, suggesting that this axis may facilitate retinal homing of cytotoxic memory T cells in BSCR^52–54^. GO enrichment analysis of the white module confirmed significant overrepresentation of NK cell-mediated cytotoxicity, granzyme-mediated programmed cell death, regulation of cell killing, and leukocyte-mediated cytotoxicity. The functional overlap between CD8^+^ T cell and NK cell cytotoxic programs in this module is consistent with previously reported elevations in NK cell frequencies and cytotoxic signatures in BSCR PBMCs and suggests that innate-like cytotoxic mechanisms may operate in parallel with adaptive CD8^+^ T cell responses in this disease.

### CD8^+^ T cells in BSCR express exhaustion markers for exhaustion and chronic antigen exposure

In addition to activation and cytotoxicity, BSCR CD8^+^ T cells showed elevated expression of exhaustion-associated genes including *TIGIT*, *PDCD1 (PD-1), HAVCR2 (TIM-3), BATF, and EOMES*. T cell exhaustion is a state of progressive functional impairment that arises under conditions of sustained antigen stimulation, as occurs in chronic viral infections, cancer, and autoimmune disease^55,56^. The co-expression of exhaustion markers alongside cytotoxic effector genes suggests partial exhaustion or a dysfunctional state, in which cells retain cytolytic capacity but show transcriptional features of chronic antigen exposure. This pattern has been described in other autoimmune conditions, including inflammatory bowel disease and systemic lupus erythematosus, where partially exhausted CD8^+^ T cells maintain inflammatory effector functions while expressing inhibitory receptors^57,58^. The upregulation of EOMES, a T-box transcription factor that drives cytotoxic differentiation and is also associated with exhaustion in chronic stimulation contexts, further supports the interpretation that BSCR CD8^+^ T cells are subject to persistent antigenic pressure^59^. Together, these findings are consistent with the association of HLA-A29 in BSCR patients and suggest that chronic MHC class I-restricted antigen presentation may drive progressive CD8^+^ T cell dysfunction alongside cytotoxic effector activity.

### Implications for BSCR pathogenesis and therapeutic targeting

The expanded and transcriptionally reprogrammed CD8^+^ T_CM-CTL_ and T_EM-CTL_ subsets identified in this study have several implications for understanding BSCR pathogenesis. First, the longevity and self-renewal capacity of T_CM-CTL_ cells provide a mechanistic basis for disease persistence and relapse propensity, as these cells can survive in circulation during apparent clinical remission and rapidly re-expand upon antigen re-encounter^23^. Second, the enhanced cytolytic programming of both memory subsets, with upregulation of perforin, granzymes, and NKG7, suggests a direct mechanism of retinal cell injury mediated by cytotoxic granule release. Third, elevated expression of tissue-homing receptors and adhesion molecules, including CX3CR1 and ITGB2, suggests these cells may preferentially traffic to inflamed retinal tissue, linking peripheral immune activation to local ocular pathology. The IFN signaling axis, including JAK-STAT pathways activated downstream of type I and II interferons, represents an attractive therapeutic target given the availability of approved JAK inhibitors in autoimmune disease. Indeed, JAK inhibitors have shown efficacy in uveitis associated with juvenile idiopathic arthritis and noninfectious uveitis^60,61^. The CX3CR1-CX3CL1 axis may offer a more selective approach to preventing cytotoxic T cell trafficking to the eye without broadly suppressing systemic immunity. Additionally, checkpoint molecules including PD-1, TIM-3 and TIGIT, which are upregulated on BSCR CD8^+^ T cells, represent potential immunomodulatory targets, although their manipulation in an autoimmune context requires careful consideration to avoid exacerbating rather than resolving inflammation^36^.

### Limitations and Future Directions

This study has several limitations. First, the scRNA-seq data analyzed here were derived from peripheral blood, and it remains unknown whether the memory T cell states identified in circulation are faithfully represented in the inflamed retina, choroid, or vitreous. Future studies incorporating paired ocular and blood samples, including analysis of aqueous humor or vitreous-infiltrating T cells, will be essential to establish the relationship between circulating and tissue-resident memory populations in BSCR. Second, while our transcriptional analyses provide strong evidence for cytotoxic reprogramming, we did not perform direct functional validation of the identified subsets, including cytotoxicity assays, cytokine production, and TCR repertoire analysis, in this study. Third, the cohort size, while comparable to other single-cell studies of rare diseases, limits statistical power for subgroup analyses and does not allow assessment of associations with clinical parameters such as disease duration, activity scores, or treatment status. Longitudinal studies examining T cell states during flare and remission will be important for establishing whether the identified memory subsets are dynamic biomarkers of disease activity. Despite these limitations, this study provides the most comprehensive single-cell characterization of CD8^+^ T cell heterogeneity in BSCR to date and establishes a framework for understanding how memory T cell dysregulation contributes to chronic ocular autoimmunity. Future work integrating TCR sequencing, paired tissue sampling, and functional assays will be critical for validating the pathogenic roles of the identified subsets and translating these findings into improved diagnostic and therapeutic strategies for patients with BSCR.

## Credit authorship contribution statement

**George Maiti:** Writing-review & editing, Writing – original draft, Conceptualization, Supervision, Project administration, Formal analysis, Data curation, Visualization, Validation, Software, Investigation, Funding acquisition. **Chai Sreenivasaiah:** Writing-review & editing, Visualization, Validation, Software, Investigation, Data curation. **Teesta Naskar:** Writing-review & editing, Visualization, Validation, Software, Investigation, Data curation. **Madhuri Koduri:** Writing-review & editing, Visualization, Validation, Software, Formal analysis, Data curation, Investigation. **Alireza Khodadadi-Jamayran:** Writing-review & editing, Visualization, Validation, Software, Investigation, Formal analysis, Data curation. **Jonas J. W. Kuiper:** Writing-review & editing, Visualization, Validation, Formal analysis. **Shukti Chakravarti:** Writing-review & editing, Visualization, Formal analysis, Data curation, Funding acquisition. **Cesar Michael Samson:** Writing-review & editing, Writing – original draft, Conceptualization, Project administration, Visualization, Validation, Investigation, Formal analysis, Funding acquisition.

## Declaration of generative AI use

During the preparation of this manuscript, the authors used ChatGPT and Claude to assist with grammar correction and language editing. The authors subsequently reviewed and revised all AI-assisted suggestions and take full responsibility for the accuracy, integrity, and final content of the manuscript.

## Acknowledgements

C.M.S. gratefully acknowledges Amy and Joe Perella for their generous philanthropic support of autoimmune eye disease research at NYU Langone Health.

## Supplemental Materials

Supplemental Figures: S1 – S6.

Supplemental Tables: Table S1 – S7.

## Supplementary Figures

**Fig. S1.**
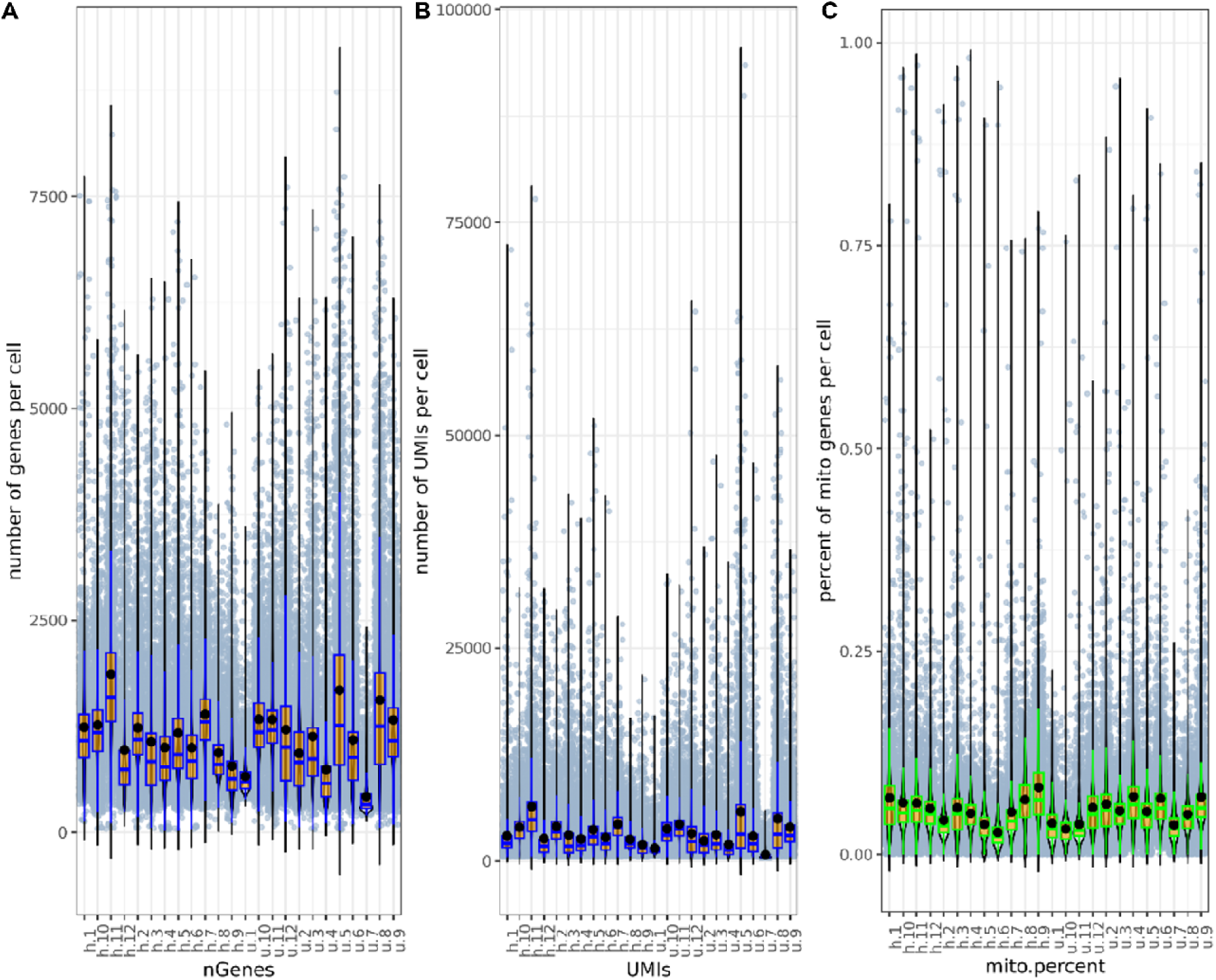
Single-cell RNA-seq quality-control metrics across samples. Distributions of three QC metrics are shown for 24 samples (h.1-h.12 represent HC samples, and u.1-u.12 represent BSCR patients). Each panel plots one metric per cell, with samples on the x-axis. **(A)** Number of genes detected per cell (nGenes). **(B)** Total number of unique molecular identifiers (UMIs) per cell. **(C)** Fraction of reads mapping to mitochondrial genes per cell (mito.percent). Gray dots are individual cells. Boxplots show the median and interquartile range. Black circles mark the mean for each sample. Error bars represent the mean ± SD. Cells with high mitochondrial content or very low gene or UMI counts are typically filtered out as low-quality or dying cells.

**Fig. S2.**
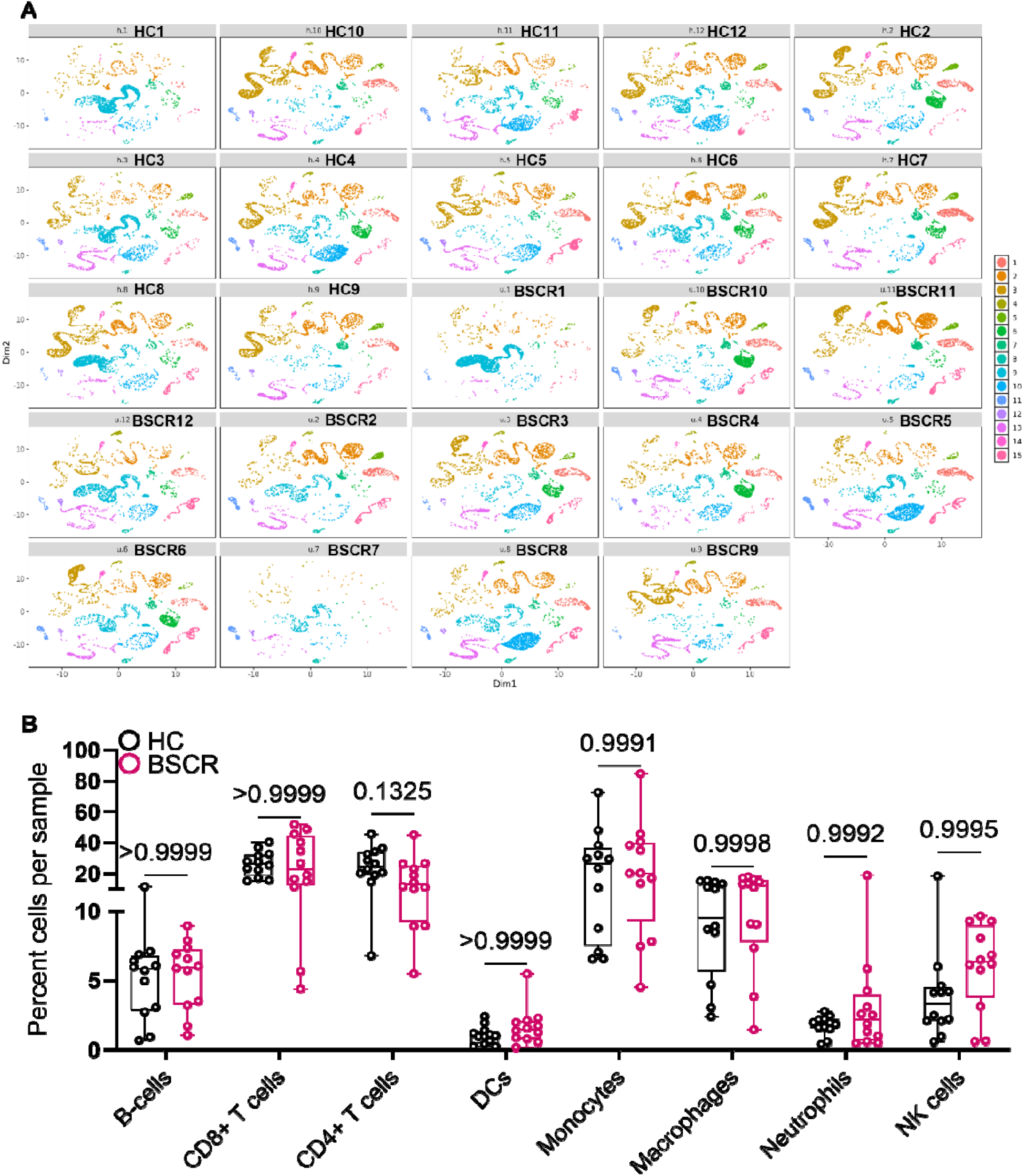
Immune cell distribution and composition in healthy controls (HC) and BSCR patients. **(A)** KNetL plot showing the distribution of 15 global clusters for each of the 24 samples: HC1-HC12 and BSCR1-BSCR12. **(B)** Bar graph shows the frequency of each major immune cell type per individual, shown as a percentage of all cells. No cell type differed significantly between groups. Statistical significance was calculated using two-way ANOVA with Sidak’s multiple comparisons. Error bars represent the mean ± SEM. p-values are indicated for each cell type.

**Fig. S3.**
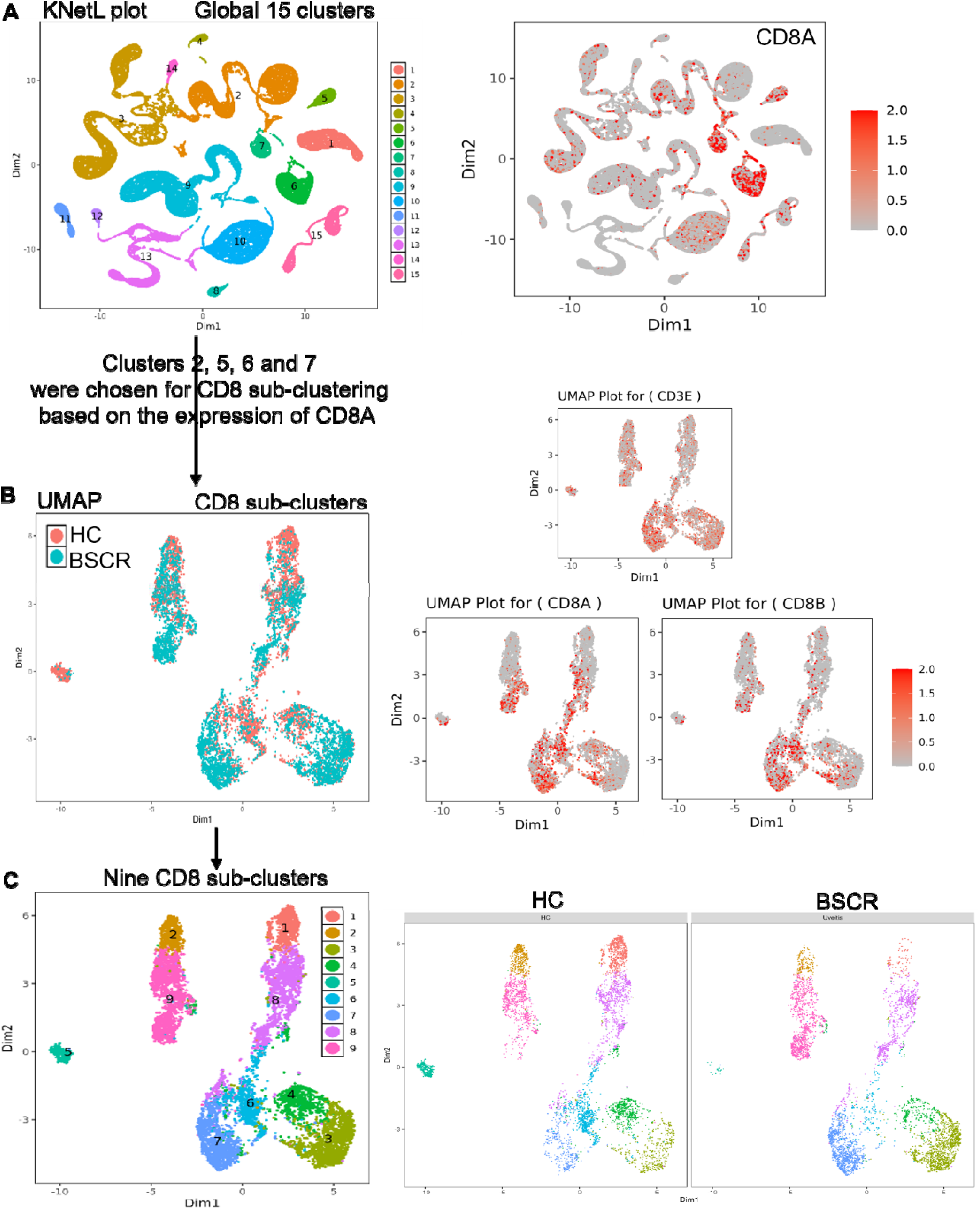
Strategy for subclustering CD8⁺ T cells from the global 15 clusters of HCs and BSCR. (**A**) KNetL embedding of all cells from HC and BSCR samples, colored by the 15 global clusters. Clusters 2, 5, 6, and 7 were selected for CD8 subclustering based on *CD8A* expression. **(B)** UMAP shows the distribution of HC and BSCR cells in the CD8 subclusters. UMAP feature plots show expression of the pan T cell marker *CD3E* and the CD8 markers *CD8A* and *CD8B*. They confirm the CD8⁺ T cell identity of the selected cells. **(C)** Subclustering of the CD8^+^ cells identified nine CD8 subclusters. The UMAP split shows the distribution of the 9 subclusters in each group (HC vs BSCR).

**Fig. S4.**
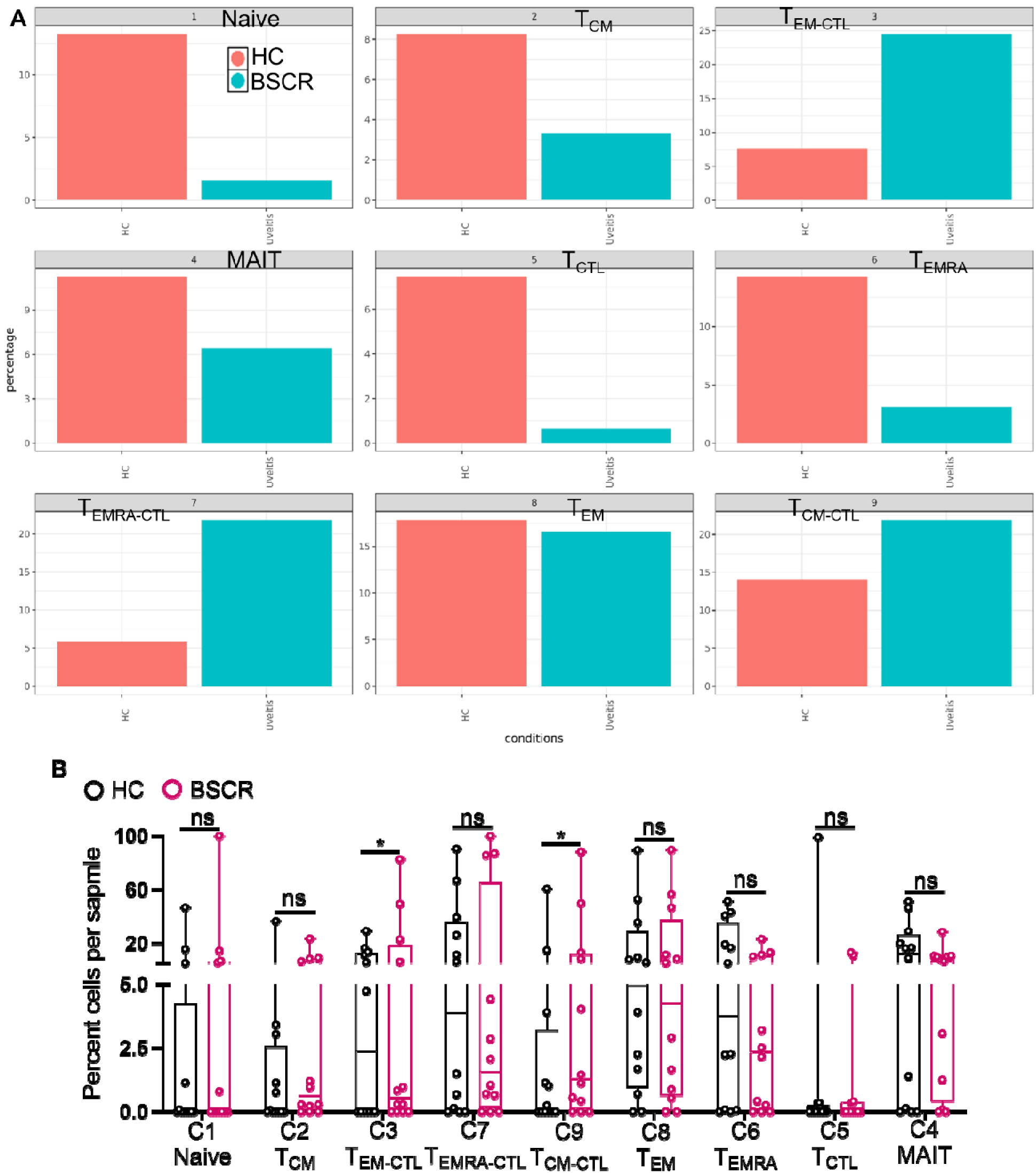
Frequency of CD8⁺ T cell subclusters in healthy controls and BSCR patients. (**A)** Percentage of CD8⁺ T cells in each of the 9 subclusters, shown separately for HC and BSCR. Cells from all samples in a group were pooled. For each group, the bars across the nine panels sum to about 100%. Subclusters are annotated by cell state: 1, Naive; 2, central memory (T_CM_); 3, effector memory cytotoxic (T_EM-CTL_); 4, mucosal-associated invariant T (MAIT); 5, cytotoxic (T_CTL_); 6, effector memory re-expressing CD45RA (T_EMRA_); 7, cytotoxic-like T_EMRA_ (T_EMRA-CTL_); 8, effector memory (T_EM_); 9, central memory cytotoxic (T_CM-CTL_). **(B)** Frequency of each CD8⁺ T cell subcluster (C1 – C9) per sample, shown as a percentage of CD8⁺ T cells in that sample. Each dot is one sample. Error bars represent the mean ± SEM. Groups were compared using Unpaired t-test with Welch’s correction. ns, not significant; \**p* < 0.05. C3 (T_EM-CTL_) and C9 (T_CM-CTL_) were significantly more frequent in BSCR compared to HC. The other subclusters did not differ significantly.

**Fig. S5.**
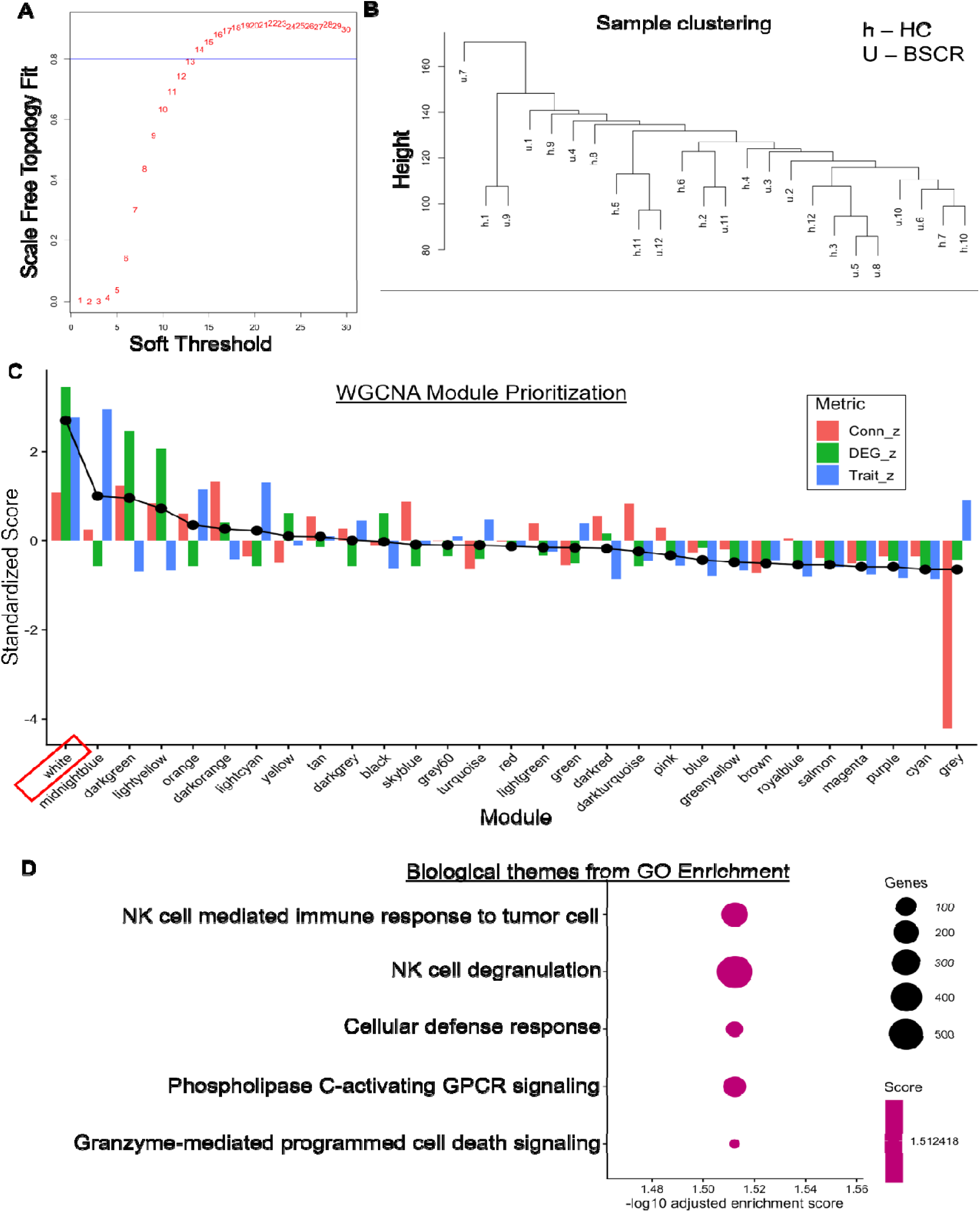
Weighted gene co-expression network analysis (WGCNA) identifies a gene module associated with BSCR. **(A)** Selection of the soft-thresholding power for WGCNA network construction. The scale-free topology fit index is plotted against the candidate soft-thresholding powers (1-30). The blue horizontal line marks the fit threshold of 0.80. A soft-thresholding power of 13 was selected as the lowest power at which the scale-free topology fit index passes this threshold. **(B)** Hierarchical clustering dendrogram of the 24 samples based on their pseudobulk gene expression profiles, showing the clustering of healthy controls (h.1–h.12) and BSCR patients (u.1–u.12), which are labeled. The y-axis represents clustering height (dissimilarity), with lower heights indicating greater similarity in gene expression profiles and higher heights indicating greater dissimilarity. **(C)** Prioritization of the co-expression modules based on an integrated composite score derived from three standardized metrics: module connectivity (Conn_z, red), DEG representation (DEG_z, green), and module–trait association (Trait_z, blue). Each module is ranked by a composite score, calculated as the mean of the three standardized metrics: connectivity, DEGs and trait. The bars represent the z-scores of the individual metrics while the black line indicates the composite score used to rank the modules. The white module (highlighted by the red box) achieved the highest composite score and was selected for further analysis. **(D)** Gene Ontology (GO) enrichment analysis of the genes in the white module. The dot plot shows enriched GO terms, with dot size indicating the number of genes associated with each term and color indicating the enrichment score; the x-axis denotes −log10 adjusted enrichment score.

**Fig. S6.**
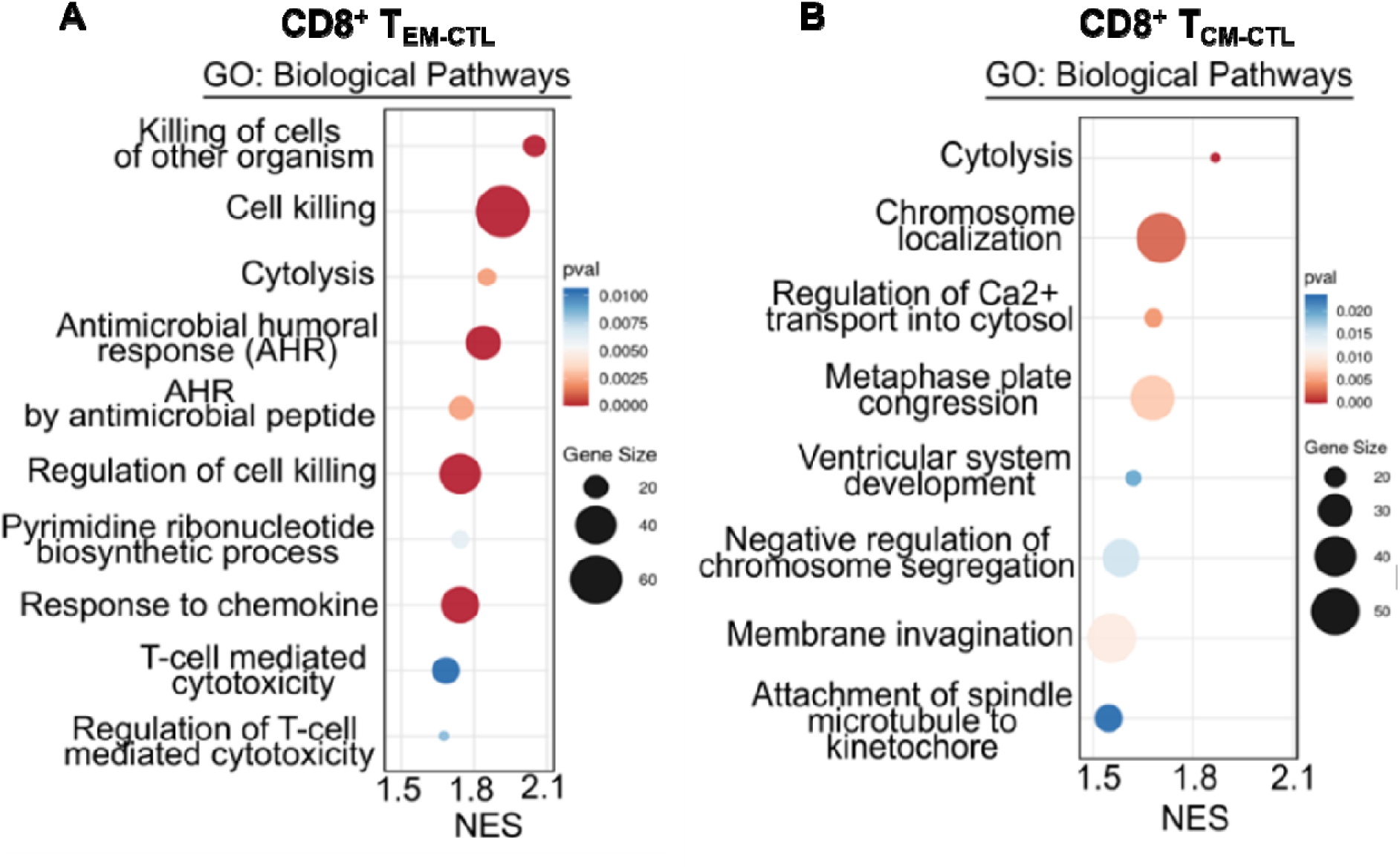
Gene Ontology (GO) Biological Processes (BP) pathway analysis indicates enrichment of cell killing and cytolysis in CD8^+^ T_EM-CTL_ and T_CM-CTL_ subsets. (**A-B**) Dot plots of selected GO-BP pathways in BSCR CD8^+^ T_EM-CTL_ **(A)** and T_CM-CTL_ **(B)** subsets, derived from GSEA of ranked DEGs. Normalized Enrichment Score (NES), which measures the degree to which genes belonging to a given GO-BP term are overrepresented at the top of the ranked gene list after normalization for gene set size; positive NES values (shown across a range of 1.5-2.1) indicate pathway activation/enrichment among upregulated genes in BSCR. Dot size is proportional to Gene Size, representing the number of dataset genes annotated to each pathway and dot color indicates the statistical significance of enrichment based on the nominal *p* value.

